# Mobile EEG is not better left alone

**DOI:** 10.64898/2026.12.11.773434

**Authors:** Robin Mathieu, Tyler M. Wiles, Charlotte R. DeVol, Daniel P. Ferris

**Author notes:** Corresponding author: Robin Mathieu.

## Abstract

Mobile electroencephalography (EEG) offers unique opportunities to investigate brain activity during movement. However, there is still no clear consensus on how to best remove movement-related artifacts. The aim of this study was to compare different mobile EEG cleaning methods across motor tasks and age groups. We used two existing datasets including 99 younger and older adults walking on a treadmill and 25 young adults playing table tennis. Six cleaning approaches were compared: no additional cleaning, dual-layer iCanClean, pseudo-reference iCanClean (R^2^ = 0.60, 0.90, and 0.98), and GEDAI. We evaluated the number of retained brain components, their dipole residual variance and ICLabel brain probability, cleaning aggressiveness, and computation time. All five cleaning methods increased the number of retained brain components in both datasets. Pseudo-reference iCanClean (R^2^ = 0.90 and 0.98) retained the highest estimated number of brain components, while R^2^ = 0.60 resulted in lower residual variances and higher brain probabilities. GEDAI also performed well but required considerably more computation time. Fewer brain components were retained in older adults than in younger adults. Pseudo-reference iCanClean showed good performance without requiring additional noise electrodes, raising questions about the necessity of dual-layer EEG systems. Our results also highlight the importance of selecting appropriate cleaning methods when studying older adults, as methodological choices may influence participant inclusion and potentially introduce a selection bias.

## I. Introduction

Mobile electroencephalography (EEG) is gaining popularity as it offers unique opportunities to study brain activity during unconstrained movement with a high temporal resolution. It yields data in milliseconds, compared to seconds for functional near-infrared spectroscopy. The development of the Mobile Brain/Body Imaging (MoBI) field has opened new perspectives for studying brain activity during complex and more natural behaviors [1]. However, recording EEG during movement also comes with a fundamental challenge: the removal of movement-related artifacts that are not of neural origin.

EEG’s major limitation is its sensitivity to non-neural signals. Even during stationary recordings, EEG signals can be contaminated by ocular activity (blinks and saccades), facial and neck muscle activity (jaw clenching), power line interference (60Hz; country specific), and other sources of electromagnetic interference [2]. These challenges become even greater when participants move their bodies in place or through space [3]. Movement causes changes in electrode–scalp impedance, electrode displacement, and cable sway that generate large artifacts [4]. During rhythmic activities such as walking, movement-related artifacts can also occur at frequencies that overlap with those of the neural signals of interest [5]. Thus, the noise introduced by movement-related artifacts makes mobile EEG recordings challenging to process.

Over the past few decades, many methods have been developed to remove non-neural signals from EEG recordings. These methods include conventional filtering (e.g., high-pass, low-pass, and notch filtering), Artifact Subspace Reconstruction (known as ASR [6]), Independent Component Analysis (known as ICA, see [7] and for the more advanced version of AMICA, see [8]) combined with automatic component classification (e.g., ICLabel,see [9]). Some processing pipelines, such as the BeMoBIL pipeline [10], combine several of these methods to automate mobile EEG data processing. More recent algorithms, such as iCanClean [11], [12] and GEDAI [13], have also shown promising results in removing non-neural signals from EEG recordings.

iCanClean (Implementing Canonical correlation to Cancel Latent Electromagnetic Artifacts and Noise) is an algorithm designed to clean mobile EEG data using noise electrodes that record artifacts. iCanClean comes from the dual-layer EEG system described by Nordin et al. (2018), in which noise electrodes were mechanically coupled to, but electrically isolated from, traditional scalp electrodes [14]. The scalp electrodes record brain activity along with artifacts such as movement-related noise and electromagnetic interference, while the noise electrodes are designed to capture artifacts without direct contact with the scalp. Using canonical correlation analysis, iCanClean identifies components of the scalp EEG signals that are strongly correlated with components of the noise signals. Components exceeding a predefined squared correlation threshold (R^2^) are then removed from the original EEG signals. Richer et al. (2020) extended the dual-layer approach by recording neck EMG and tested whether including those channels in ICA improved signal recovery [15]. Downey and Ferris (2023) made iCanClean available as an EEGLAB plugin and validated its ability to retain brain signals with a phantom head [11], and Gonsisko et al. (2023) evaluated how the correlation threshold and window length, parameters that can be modified in iCanClean, affect cleaning performance during walking [12]. Downey and Ferris (2023) presented two versions of the iCanClean algorithm: dual-layer and pseudo-reference. The second version does not need actual noise electrodes. Instead, pseudo-reference signals are generated directly from the EEG recordings by applying a temporal filter designed to attenuate neural activity while retaining noise. These pseudo-reference signals are then used in the canonical correlation analysis in the same way as the noise signals recorded with a dual-layer EEG system. Importantly, the temporal filter is only used to generate pseudo-reference signals, while the identified noise components are removed from the original EEG signals. Pseudo-iCanClean showed similar or even better results than iCanClean using noise electrodes in several experimental conditions on an electrical phantom head, based on a data quality score assessing the recovery of simulated brain activity [11]. However, the influence of the parameters (i.e., correlation threshold, moving window duration, and frequency range used to generate the pseudo-reference signals) on the performance of pseudo-iCanClean remains poorly understood, and its performance compared to dual-layer iCanClean has not been extensively investigated during human movement. In that paper, the authors also compared their method to other EEG processing pipelines (i.e., Artifact Subspace Reconstruction, automatic canonical correlation analysis, and adaptive filtering) [11]. iCanClean outperformed these three methods across all tested experimental conditions, with pseudo-iCanClean offering the additional advantage of eliminating the need for a dual-layer EEG system.

GEDAI is another recently developed EEG cleaning algorithm proposed by Ros et al. (2025). GEDAI stands for Generalized Eigenvalue De-Artifacting Instrument [13]. Unlike iCanClean, which relies on measured or estimated noise signals, GEDAI uses a head model to predict how cortical activity appears at the electrode level. More specifically, GEDAI uses the lead field matrix of an EEG forward model to compute a theoretical covariance matrix representative of brain-generated activity. Using generalized eigen decomposition, GEDAI then compares this theoretical covariance matrix with the covariance matrix of the recorded EEG signals to identify and remove components that poorly match the expected spatial patterns of brain activity. The threshold used to distinguish neural from artifactual components can be automatically optimized by the algorithm. This procedure is applied across different frequency bands and time windows to account for the changes in artifact characteristics over time. Similar to pseudo-iCanClean, GEDAI does not require additional noise electrodes and can therefore be used with traditional EEG systems.

Despite the growing number of available EEG cleaning methods, there is still no clear consensus on how to best process mobile EEG data to remove movement-related artifacts [3], [16]. While dual-layer EEG systems allow the direct recording of movement-related artifacts, these systems are not available to all research groups because of their higher cost, required modifications, and increased amount of data to process compared to traditional EEG systems. With the development of new algorithms such as pseudo-iCanClean and GEDAI, it remains unclear whether additional noise electrodes are still necessary to efficiently clean mobile EEG recordings.

The aim of this study was to provide practical guidance for researchers processing mobile EEG data and to better understand how methodological choices can influence the recovery of brain components from these recordings. To address this aim, we used two existing MoBI datasets to compare six approaches to cleaning EEG signals (no additional cleaning, dual-layer iCanClean using noise electrodes and EMG, pseudo-iCanClean using three different correlation thresholds, and GEDAI using default parameters). Our main outcome was the number of identified independent brain components after ICA. However, a method that performs better based on one criterion may not necessarily perform better based on another. We therefore also evaluated the quality of the retained brain components (dipole residual variance and ICLabel brain probability [9], [17], [18]), the extent to which the original EEG signals were modified (i.e., cleaning aggressiveness), and the time required to run each pipeline. Comparing these methods based on multiple criteria should help researchers choose the most appropriate method given their data, research objectives, and available resources. The use of two datasets involving different motor tasks (treadmill walking and table tennis) allowed us to investigate whether the performance of the different cleaning methods was consistent across different movement contexts. In addition, the Mind in Motion dataset [19], [20] offered us the opportunity to investigate whether the performance of the different cleaning methods depended on age and physical function. Given the potential differences in the characteristics of EEG recordings across populations, identifying cleaning methods particularly suited to older adults may be important for future mobile EEG studies.

## II. Materials AND METHODS

### A. Participants

Data from two independent datasets were included in the present study.

The first dataset [19], [20], included 31 young adults (16 Female; 23.94 ± 3.66 Years Old); 26 high functioning older adults (14 Female; 73.38 ± 5.09 Years Old; 11.04 ± 0.82 Short Performance Physical Battery Score), and 42 low functioning older adults (25 Female; 75.45 ± 6.35 Years Old; 8.10 ± 1.05 Short Performance Physical Battery Score) [21]. Older adults were considered high functioning if they achieved a score of ten or more on a Short Physical Performance Battery Test [21]. All participants were free from disorders that impair muscle function or mobility, uncorrectable visual impairment, and contraindications to magnetic resonance imaging, and scored 24 or higher on the Montreal Cognitive Assessment [21]. All participants provided written informed consent before participating. This study was approved by The University of Florida Institutional Review Board (IRB 201802227).

The second dataset included 25 participants (10 females; age: 21.96 ± 3.76 years, mean ± SD) enrolled in a separate study [22]. All participants were right-handed, self-reported being fit to play, had normal or corrected-to-normal vision, and were sufficiently skilled to hit the ball while playing. The study protocol was approved by the University of Florida Institutional Review Board, and written informed consent was obtained from all participants.

### B. Electroencephalography

The same EEG system was used to collect both datasets. Four BrainVision LiveAmp 64 amplifiers recorded EEG data at 500 Hz with 120 channels (Brain Products GmbH, Germany) recording electrical activity over the scalp, 8 channels recording neck muscles, and 120 noise electrodes mechanically coupled to each cortical electrode but facing away from the head [14], [15], [23]. The 5% electrode placement system was followed at the scalp in addition to the eight electrodes (TP9, P9, PO9, O9, O10, PO10, P10, and TP10) placed bilaterally on the sternocleidomastoid and upper trapezius [24]. The second layer included 120 additional noise electrodes mechanically coupled to each scalp electrode, facing away from the skin. A conductive fabric cap wrapped over the dual-layer EEG system created artificial skin to minimize movement and record noise using the electrodes facing away from the scalp. An abrasive electrolyte-gel and high-viscosity electrolyte-gel was used for the scalp and noise electrodes, respectively. Prior to data collection, the scalp electrode impedances were addressed to be below 15 kΩ and the ground and reference electrodes below 5 kΩ. The ground and reference electrodes were located at Fpz and CPz, respectively. Electrode locations were digitized with a 3D structured-light scanner (ST01, Optical Inc., San Francisco, CA, USA) mounted on an Apple iPad.

### C. Treadmill Protocol – Dataset 1

We analyzed only the noisiest part of the trials from the Mind in Motion study (dataset 1): the uneven terrain conditions. For each participant, the analysis included one 3-min seated, eyes-open resting trial and eight 3-min treadmill walking trials, totaling 27 min. Participants completed two walking trials in each of four terrain conditions (flat, low, medium, and high). (PPS 70 Bari-Mill, Woodway, Waukesha, WI, USA; 70 cm × 173 cm walking surface). The uneven terrain was created using rigid polyurethane disks (12.7 cm diameter) affixed to the treadmill surface. Four terrain conditions were used, varying in surface height: flat (green painted disks; 0 cm; 0 cm variability), low (yellow disks; 100% at 1.3 cm; 0.6 cm variability), medium (orange disks; 50% at 1.3 cm and 50% at 2.5 cm; 1.0 cm variability), and high (red disks; 30% at 1.3 cm, 20% at 2.5 cm, and 50% at 3.8 cm; 1.6 cm variability). Each terrain condition was completed twice, with the order of terrain conditions randomized across participants. Participants completed both trials for a given terrain condition before proceeding to the next condition.

During all treadmill trials, participants wore a safety harness attached to an overhead rail (Portable Track System, Solo-Step, North Sioux City, SD, USA). The harness did not provide weight support but was used to prevent falls.

### D. Table Tennis Protocol – Dataset 2

Participants played a variety of table tennis trials segmented into four blocks of 15 minutes. Within each block, half of the trials were with a human opponent, and the other half were with a ball machine opponent. The participants played either competitively or cooperatively for 7.5 min. Participants were instructed to try winning a 21-point game in the competitive trials, switching serves every five points. In the cooperative trials, participants were instructed to work together with the human player to keep the ball in play as long as possible. The human player was experienced and scaled their play to the level of the participant. We collected a 5-min standing baseline at the beginning and end of the experiment, totaling around 70 min of data collection (not including breaks).

### E. Electrocortical Processing and Source Localization

All datasets underwent the same initial preprocessing (see Fig. 1) with custom MATLAB Scripts that included functions from EEGLAB (v2026.0.0) [25]. EEG and noise channels were high-pass filtered at 1 Hz, whereas EMG channels were high-pass filtered at 20 Hz (*eegfiltnew*). Channels were then referenced to the group average and CleanLine was used to remove 60-Hz powerline noise and its harmonics. Channels exceeding three-standard-deviations from the mean of each dataset (EEG, Noise, and EMG) were removed, and the remaining channels were re-referenced to the common average within their set [26]. The three-standard-deviation removal was then repeated once more.

**Fig 1:**
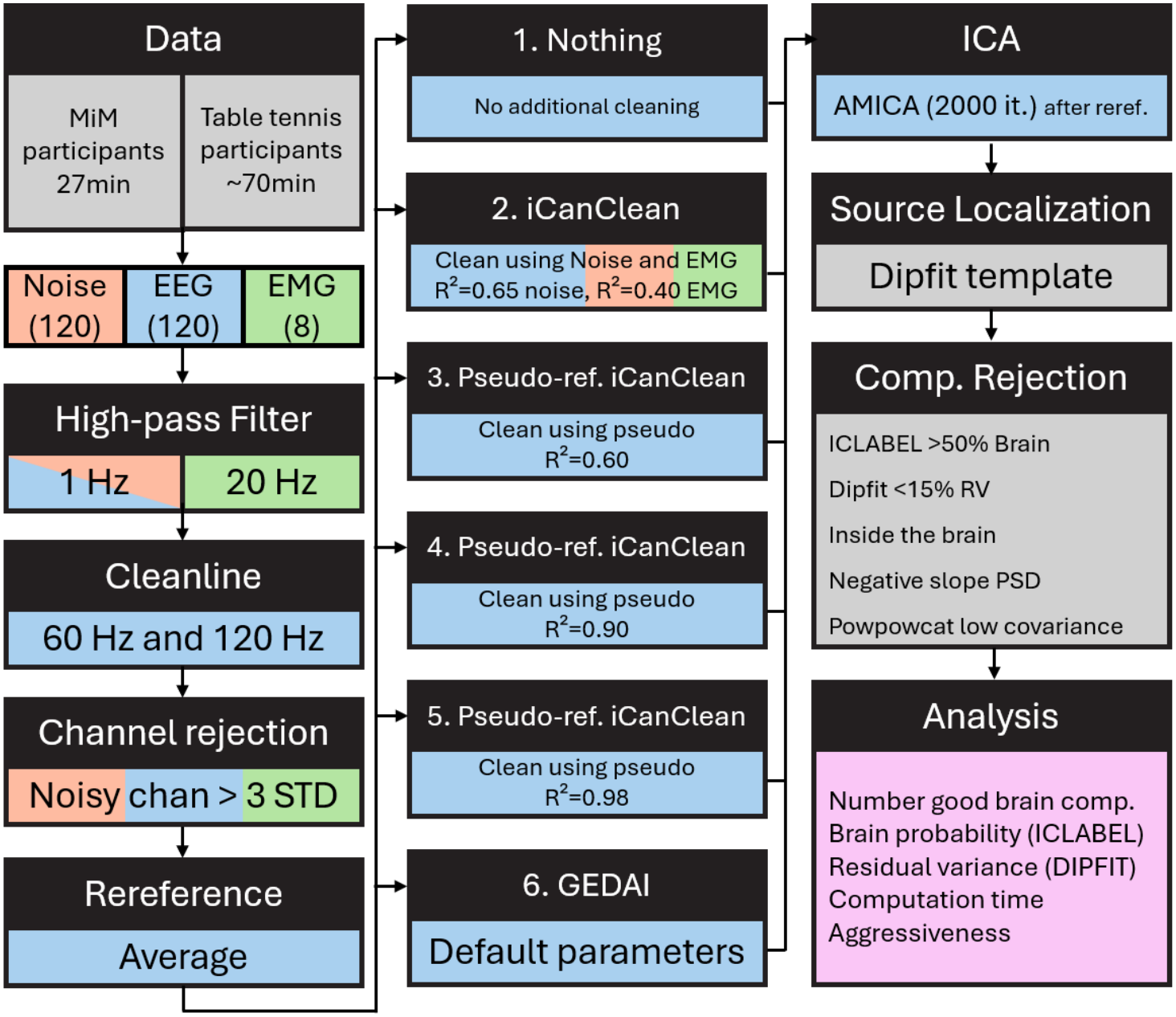
Overview of the EEG processing pipelines. Data from the Mind in Motion and table tennis datasets underwent identical initial preprocessing before being submitted to six cleaning approaches: (1) no additional cleaning, (2) standard iCanClean using noise-reference electrodes and electromyography (EMG) signals, (3–5) pseudo-reference iCanClean with three different correlation thresholds (R^2^ = 0.60, 0.90, and 0.98), and (6) GEDAI with default parameters. Following cleaning, EEG data were re-referenced and submitted to adaptive mixture independent component analysis (AMICA). The resulting components were source localized using dipole fitting. Good brain components were selected on five criteria. Cleaning pipelines were compared in terms of the number of retained brain components, dipole residual variance and ICLabel brain probability, computation time, and cleaning aggressiveness.

Following this initial preprocessing, six cleaning approaches were compared (using the same number of electrodes, see Fig. 1): (1) no additional cleaning; (2) normal iCanClean using both the recorded noise electrodes and EMG signals with classic parameters R^2^ = 0.65 and R^2^ = 0.4 respectively; (3) iCanClean using pseudo-reference noise electrodes with an *R*^2^ threshold of 0.6; (4) iCanClean using pseudo-reference noise electrodes with an *R*^2^ threshold of 0.9; (5) iCanClean using pseudo-reference noise electrodes with an *R*^2^ threshold of 0.98; and (6) GEDAI (v1.5) using automatic denoising strength, an epoch size of 12 wave cycles, a low-cut frequency of 0.5 Hz, and a leadfield matrix interpolated to the digitized electrode locations, with parallel processing enabled and no epoch rejection (default parameters). For all iCanClean approaches, a 4-s moving window was used following the recommendations of Gonsisko et al. (2023). For normal iCanClean, an R^2^ threshold of 0.65 was selected based on previous findings demonstrating its effectiveness in cleaning mobile EEG data [12]. For pseudo-reference iCanClean, pseudo-reference noise channels were generated by duplicating the EEG channels and applying a 5–45 Hz band-stop filter to the duplicated signals. Higher R^2^ thresholds were considered for pseudo-reference iCanClean because the pseudo-reference signals are derived directly from the EEG signals and are therefore inherently more strongly correlated with them than independently recorded noise-reference signals. Preliminary analyses indicated that an R^2^ threshold of 0.98 resulted in a similar number of rejected canonical components to normal iCanClean with an R^2^ threshold of 0.65. Two additional thresholds (R^2^ = 0.60 and 0.90) were selected for exploratory purposes to investigate the influence of cleaning aggressiveness on the quality of the resulting EEG data.

Following each cleaning approach, the EEG data were re-referenced and then submitted to adaptive mixture independent component analysis (AMICA [8]) to decompose the scalp-recorded signals into independent components. Independent components were then source localized using dipole fitting and a template head model using digitized electrodes locations [17], [18]. Components were classified as brain components based on a ≥50% probability of brain classification (ICLabel [9]), a negative power spectral density slope between 2 and 40 Hz, residual variance ≤15% for dipole fitting, a dipole located within the brain, and a low (<8 Hz) and high (>30 Hz) frequency within-independent component cross-frequency power-power coupling (covariance) <0.35 [27]. Components meeting all these criteria were retained as “good brain components” (see Fig. 1).

### F. Quality Assessment Criteria

Our main criterion was the number of “good” brain components (described in the Electrocortical Processing and Source Localization section), which is a commonly used measure of ICA decomposition quality in source localization [12], [28]. A higher number of retained brain ICs was considered indicative of better decomposition quality, as it suggests that more physiologically plausible brain sources could be identified following preprocessing. However, this measure does not directly assess whether neural information was preserved during artifact removal.

To go further on the characterization of the cleaning methods, we assessed their computational time and cleaning aggressiveness. Computation time was measured using standard desktop workstations (Intel Xeon w3-2423, 32 GB RAM, Windows 11 for the MiM dataset, Intel i9-14900K, 64GB RAM, Windows 11 for the table tennis dataset). Only the time required to perform the cleaning procedure was considered, including the generation of pseudo-reference channels when applicable, excluding processing steps such as AMICA and source localization that were performed in the same way across conditions. Cleaning aggressiveness was quantified as the variance of the difference between the original and cleaned EEG signals, summed across channels and expressed as a percentage of the total variance of the original EEG signals (0-100%). Higher values indicate greater modifications of the original EEG data. Importantly, this metric does not distinguish between the removal of artifacts and the alteration of physiological brain activity.

### G. Statistical Analysis

We deployed Bayesian multilevel regression models to investigate how cleaning method and group influence the number of good components, their residual variance, and brain probability [29], [30], [31]. The dependent variable of the first model is the summed number of good components for each participant within each cleaning method. That model included a Poisson distribution and an interaction between cleaning method (Categorical Factor: Nothing, Normal, ICC60, ICC90, ICC98, GEDAI) and group (Categorical Factor: Young, High-Functioning Older Adult, Low-Functioning Older Adult). We then applied that same model to the dipole residual variance (lognormal distribution) and brain probability (Beta distribution) for only the dipoles meeting our six criteria stated in II.E. Additionally, those two models included random dipole intercepts nested within each participant. Finally, we applied the same statistical design to the table tennis dataset without the effect of group, because only young adults participated. All potential scale reduction factors were equal to 1.00. The bulk and tail effective sample sizes were at least 1233 for the fixed and random effects across all deployed models.

We also deployed Bayesian multilevel regression models to investigate how cleaning method and group influence the duration required to run, and aggressiveness, of each cleaning method. The two models on the Mind in Motion data investigated an interaction between cleaning method and group and the two models on the table tennis data only investigated the effect of cleaning method. All four models used Normal as the reference because Nothing requires no additional cleaning. Additionally, all four models incorporated a random intercept per participant and uninformed priors. Models for duration used a lognormal distribution and the models for aggressiveness used a Beta distribution. All potential scale reduction factors were equal to 1.00. The bulk and tail effective sample sizes were at least 1399 for the fixed and random effects across all deployed models.

The use of Bayesian statistics does not provide a traditional p-value used for null hypothesis significance testing (i.e., p<0.05). Instead, we provide the posterior distribution, which shows the expected median of our outcome variables, given the available data, methodological interventions, and grouped participants (for Mind in Motion). Credible intervals excluding one are used as a broad rule of thumb to suggest effects on our outcome variables. The width of those intervals reflects the precision of the estimate, with narrower intervals indicating greater certainty. Additionally, a credible interval that straddles a rate or odds ratio of one suggests uncertainty about whether the outcome variable increases or decreases as a function of each model’s input parameters. When the posterior distribution moves away from one, we gain strengthening confidence regarding the likelihood of our inputs influencing our outcome variable. Considering the novelty of MoBI, pseudo-ICC, and GEDAI, we avoid using a region of practical equivalence for assessing null effects, as there are no universally agreed-upon thresholds for what can be determined a “significant” effect [32]. While some effects might show a clear difference between cleaning methods and groups, we encourage the reader to draw upon their prior expectations and experiences in the field to make their own conclusions about whether a cleaning method meaningfully improves the number of components, residual variance, and brain probability, given the unique contexts of their laboratory and research strategy, and what they deem to be important.

## III. Results

### Mind in Motion Analysis

Fig. 2 to 4 refer to the results obtained from the Mind In Motion dataset. ICC98 obtained the greatest number of selected components, followed by ICC90, GEDAI, ICC60, Normal, and Nothing. The multilevel models show clear evidence that each method extracts more components compared to Nothing. Pairwise comparisons reveal very similar performance between ICC98, ICC90, and GEDAI. Young adults were estimated to almost always retain the most brain components, followed by the high- and then low-functioning older adults. The older adults interacting with each cleaning method tended to retain fewer brain components compared to the young adults when using Nothing, with the only exception being low-functioning older adults with GEDAI and ICC60. Using a minimum of five brain components as an inclusion criterion (as it has been done in prior work [33], [34], [35]), 29, 18, 14, 7, 10, and 11 participants would have been excluded following Nothing, Normal, ICC60, ICC90, ICC98, and GEDAI, respectively (see Supplementary Table 1 for details on the groups).

**Fig 2:**
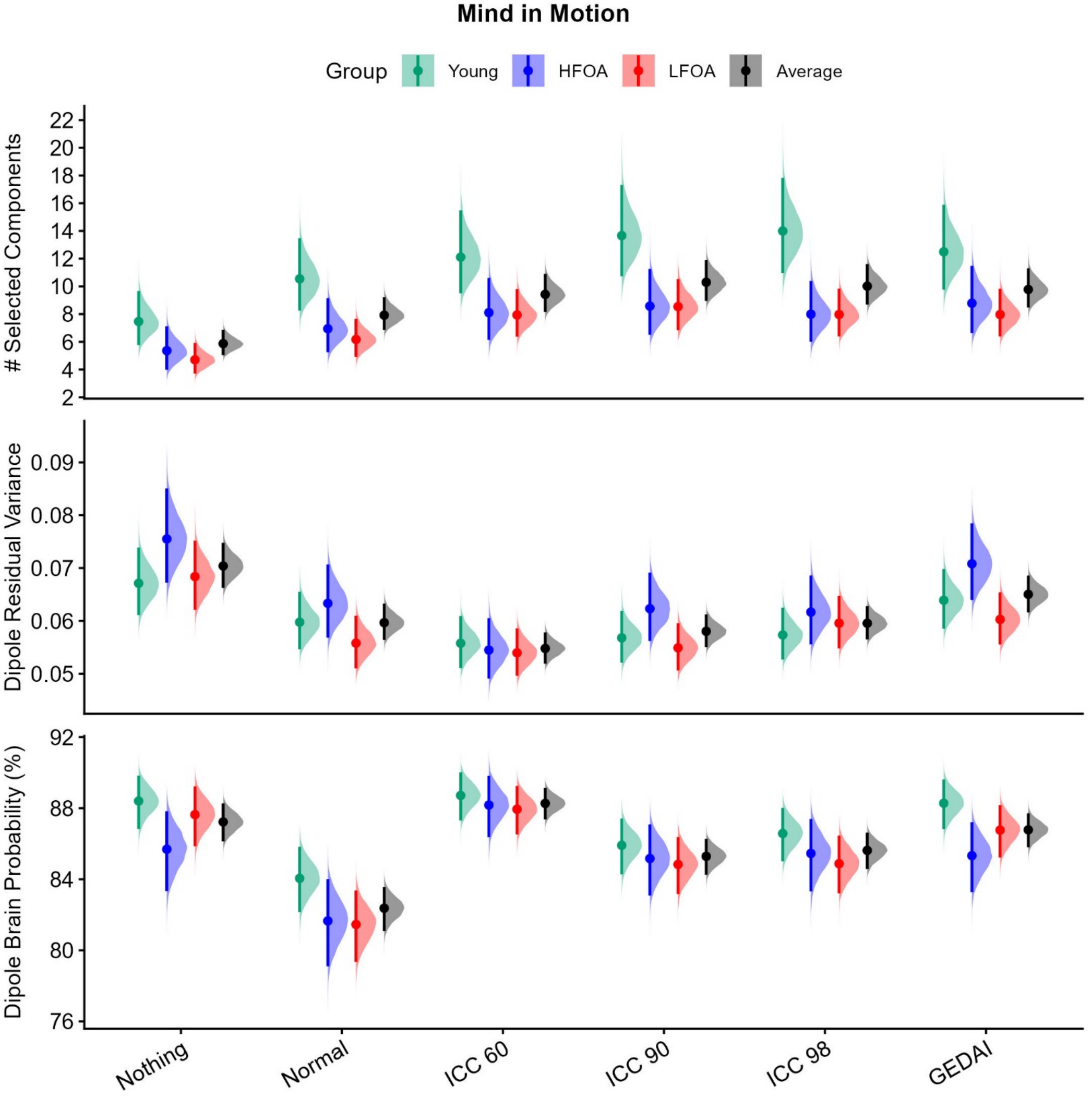
Mind in Motion data. The half-eye plots show posterior distributions of the model-estimated mean outcome for each cleaning method, colored by group, with posterior medians and 95% credible intervals. “Average” represents the posterior distributions of the cleaning methods, averaged over the three groups. High and low functioning older adults are abbreviated to HFOA and LFOA, respectively.

**Fig 3:**
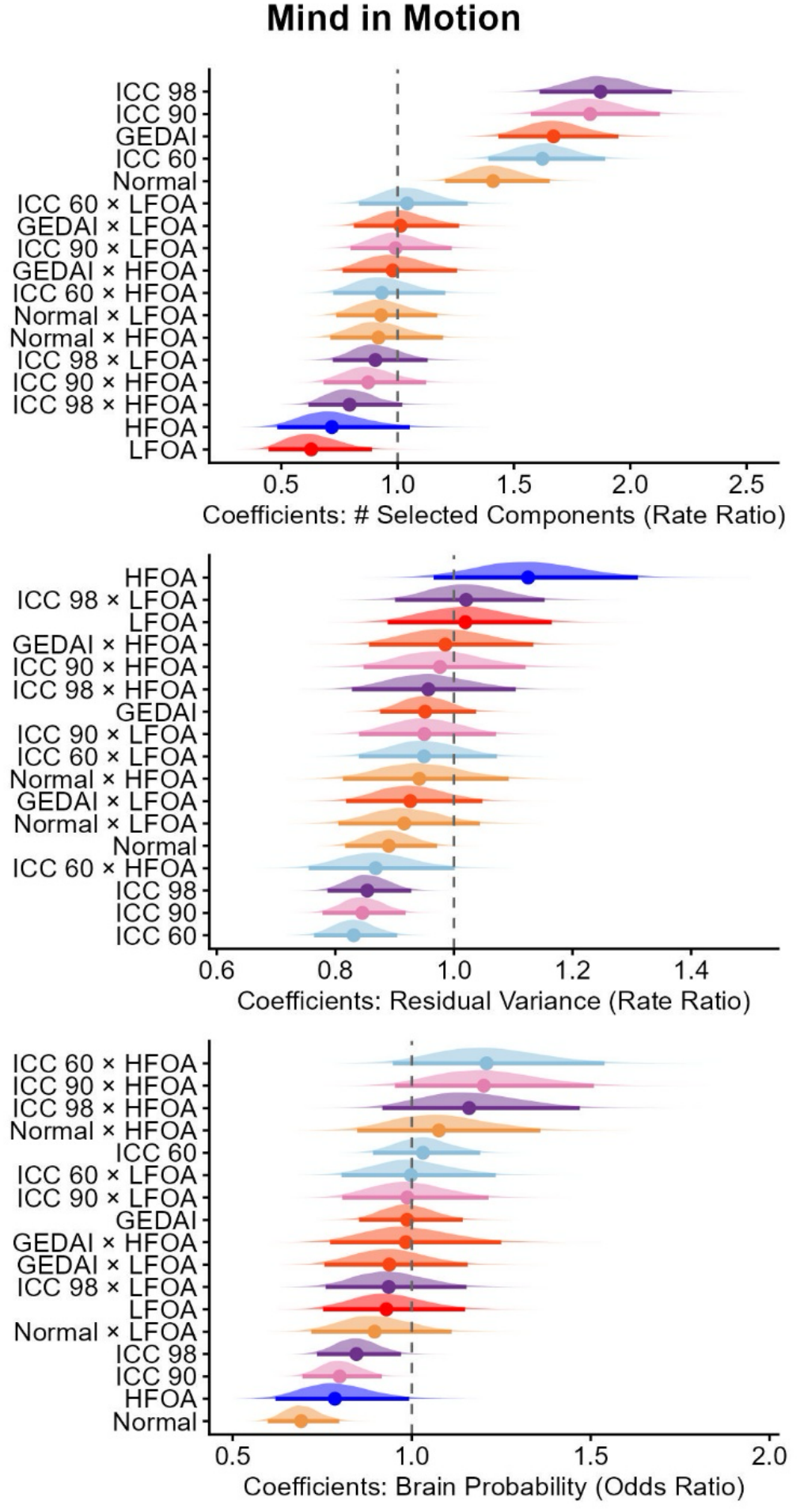
Mind in Motion data. Coefficient plots show posterior distributions of the regression coefficients relative to the reference (Nothing, Young). Coefficients for the log-linked outcomes are exponentiated and therefore shown as rate ratios or odds ratios. The density represents the posterior distribution, the point represents the posterior median, and the horizontal interval represents the 95% credible interval. Distributions are colored by cleaning method. High and low functioning older adults are abbreviated to HFOA and LFOA, respectively. X denotes interacting terms. Positive rate or odds ratios suggest more brain components, higher residual variance, or higher brain probability compared to the reference.

ICC60 contained the lowest residual variance after dipole fitting, followed by ICC90, ICC98, Normal, GEDAI, and Nothing. High-functioning older adults were generally estimated to have higher residual variances compared to younger adults. The uncertainty of the posterior centered near zero suggests that the low-functioning older adults contained the same residual variance as young adults. Credible intervals for all interactions included zero, suggesting uncertain and subtle fluctuations in residual variances based on cleaning method and group (although ICC60 high-functioning older adults barely contain zero). Averaging over the three groups and investigating the pairwise comparisons between cleaning methods, however, reveals clearly different residual variances in many cases.

ICC60 obtained the highest brain probabilities, followed by Nothing, GEDAI, ICC98, ICC90, and Normal. The multilevel models show clear evidence that Normal, ICC98, and ICC90, all obtained lower brain probabilities compared to Nothing. The same can be said for high-functioning older adults compared to younger adults. Low-functioning older adults also resulted in lower brain probabilities compared to younger adults, although with greater uncertainty than their high-functioning peers. Like the residual variances, there are subtle differences in the interacting terms, but many are too weak for clear effects with the exceptions for high-functioning adults cleaned with ICC60-98, which tended to retrieve higher brain probabilities. Again, after averaging over the three groups, the pairwise comparisons between cleaning methods often result in clear differences in brain probabilities.

### Table Tennis Analysis

The table tennis results are strikingly similar to the Mind in Motion results (Supplementary Fig. 1-3). ICC90 (formerly second) obtained the greatest number of selected components, followed by ICC98 (formerly first), ICC60 (formerly fourth), GEDAI (formerly third), Normal, and Nothing. ICC60 contained the lowest residual variance, followed by ICC90, ICC98, Normal, GEDAI, and Nothing. This result is identical to the Mind in Motion data. ICC60 obtained the highest brain probabilities, followed by GEDAI (formerly third), Nothing (formerly second), Normal (formerly sixth), ICC98 (formerly fourth), and ICC90 (formerly fifth). Pairwise comparisons between each cleaning method reveal many clear differences in the number of selected components, residual variance, and brain probability.

The following results are visualized in Fig. 5 and Supplementary Fig. 4 & 5. For the Mind in Motion data, GEDAI requires an over seven-fold increase in run time compared to Normal, whereas pseudo-reference cleaning took half as long as Normal, with ICC98 being the quickest. Younger adults were the quickest to process, with low-functioning older adults taking the longest to complete and high-functioning older adults were estimated to take the same amount of time as young adults. No interactions influenced run times. Run times for the table tennis data are similar, where GEDAI requires an over eight-fold increase in run time compared to normal, whereas pseudo-reference cleaning took half as long as Normal, with ICC98 being the quickest, again. For the Mind in Motion data, ICC60 was the most aggressive, followed by ICC90, GEDAI, ICC98, and Normal. In general, data cleaning was most aggressive on young adults, followed by high- and low-functioning older adults, respectively, which were nearly half as aggressive. Aggressiveness in the table tennis data was identical to the Mind in Motion data, barring an overall increase in aggressiveness across all cleaning methods.

**Fig 4:**
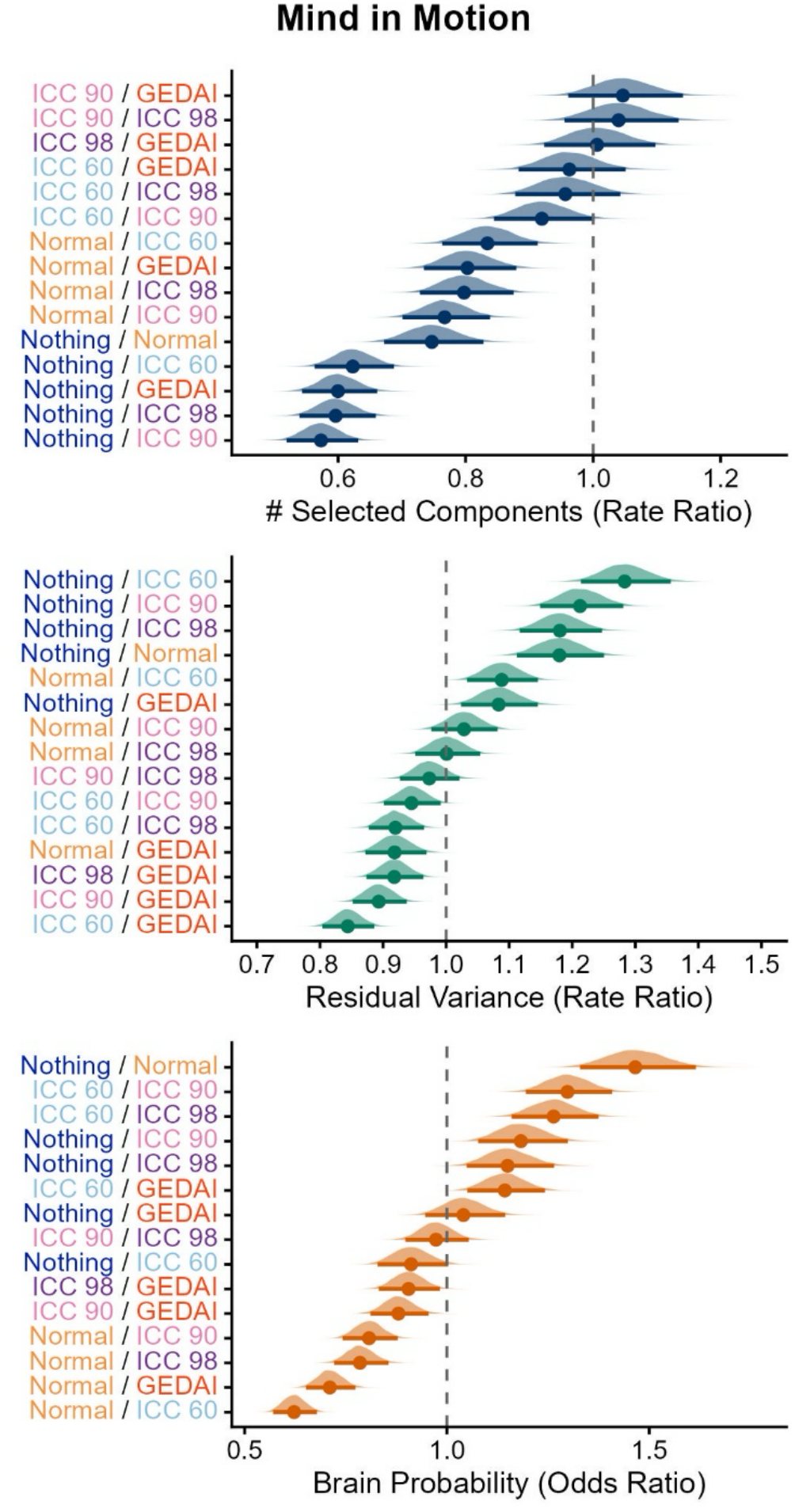
Mind in Motion data. Contrast plots show posterior distributions for pairwise comparisons between cleaning methods. The density represents the posterior distribution, the point represents the posterior median, and the horizontal interval represents the 95% credible interval. Labels are colored by cleaning method. Positive rate or odds ratios indicate more brain components, higher residual variance, or higher brain probability in the numerator compared to the denominator.

**Fig 5:**
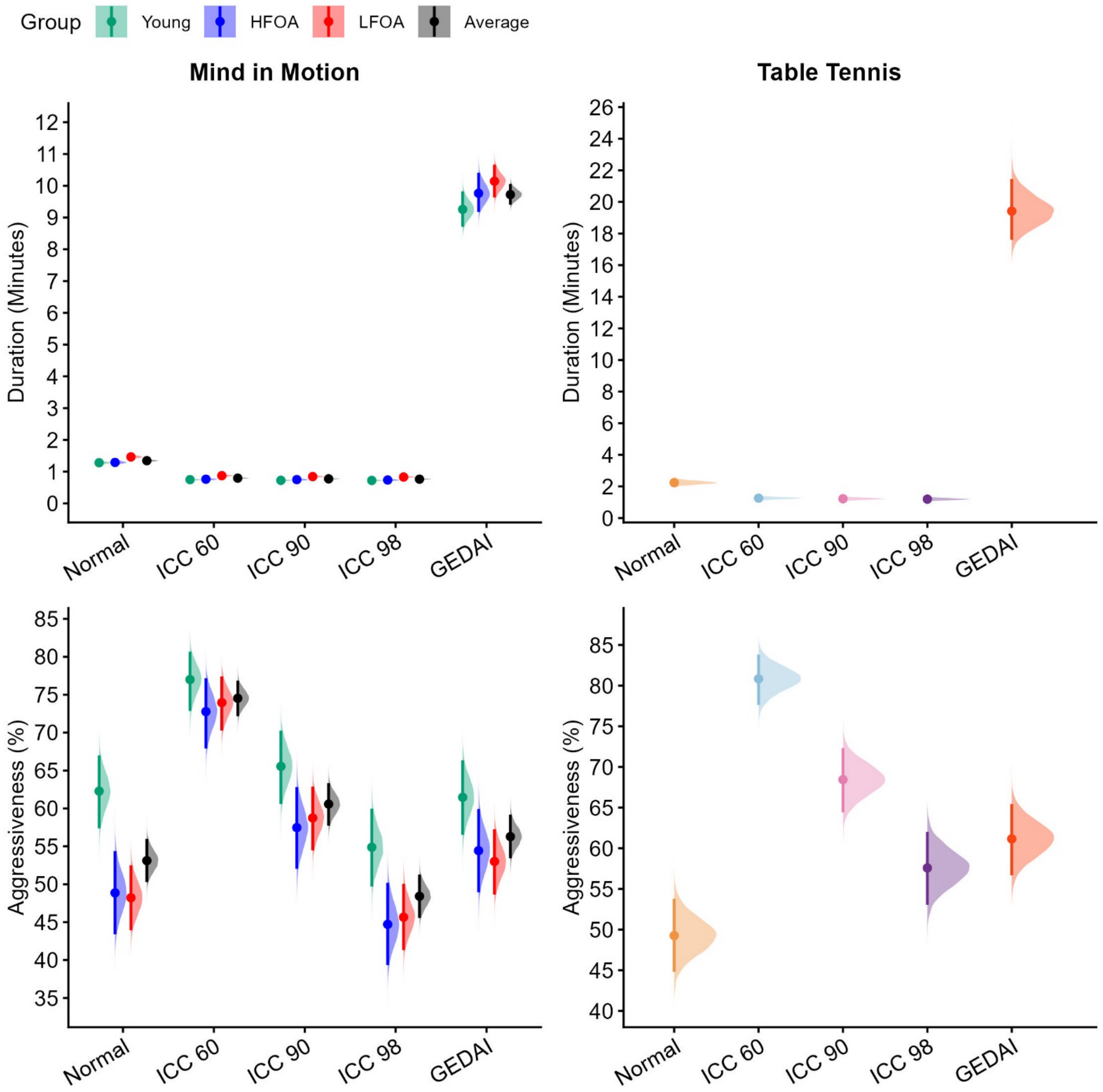
Mind in Motion (Left) and table tennis (Right) data. The half-eye plots show posterior distributions of the model-estimated mean outcome for each cleaning method, colored by group, with posterior medians and 95% credible intervals. “Average” represents the posterior distributions of the cleaning methods, averaged over the three groups. High and low functioning older adults are abbreviated to HFOA and LFOA, respectively.

## IV. Discussion

Delorme (2023) stated that “EEG is better left alone”, showing that additional cleaning steps applied to stationary EEG recordings did not necessarily improve the detection of task-related brain activity [36]. However, mobile EEG recordings present additional challenges due to movement-related artifacts and potentially greater exposure to electromagnetic interference. Our results suggest that, in a mobile context, additional cleaning is beneficial, as all five cleaning methods increased the number of retained brain components compared to no additional cleaning, in both datasets with GEDAI and pseudo-reference iCanClean (R^2^ = 0.98 or R^2^ = 0.90) retaining the highest number of brain components.

All five cleaning methods increased the number of retained brain components, but they did not perform equally. In both datasets, pseudo-reference iCanClean (R^2^ = 0.98 or R^2^ = 0.90) retained the highest estimated number of brain components. GEDAI also performed well, especially in the Mind in Motion dataset. Ros et al. (2025) reported that GEDAI outperformed several commonly used EEG cleaning methods (i.e., artifact subspace reconstruction and ICA combined with ICLabel or MARA), particularly in its ability to recover ground-truth EEG signals in the presence of multiple sources of artifacts and low signal-to-noise ratios [13]. However, their comparison was only performed at the electrode level, and they did not investigate how these cleaning methods would affect the independent components obtained after ICA. They also did not include iCanClean with actual or pseudo-reference electrodes in their comparison. On the other hand, Downey and Ferris (2023) already compared iCanClean with artifact subspace reconstruction, adaptive filtering, and automatic canonical correlation analysis and showed that iCanClean performed better in the presence of high artifacts, including facial and neck muscle activity and eye movements [11]. We therefore decided not to reproduce this comparison but rather to compare GEDAI with different implementations of iCanClean and investigate their impact at the independent component level.

Interestingly, the three pseudo-references iCanClean performed better than normal iCanClean despite not requiring additional noise-reference electrodes. Similar findings were reported by Downey and Ferris (2023), who showed that pseudo-reference iCanClean could better recover simulated brain activity than dual-layer iCanClean in some experimental conditions on an electrical phantom head, particularly in the presence of walking-related artifacts [11]. The good performance of both pseudo-reference iCanClean and GEDAI in our two datasets raises questions about the necessity of dual-layer EEG systems for mobile EEG recordings. Dual-layer EEG systems are expensive and require more time and resources for data collection. Our results suggest that a traditional EEG system combined with an appropriate cleaning method (pseudo-reference iCanClean or GEDAI) is sufficient to extract brain components during movement. However, the advantage of directly recording noise signals may depend on the nature of the artifacts contaminating the EEG recordings. For example, the increasing use of virtual reality in mobile EEG experiments may introduce additional sources of electromagnetic interference that could be captured by dedicated noise electrodes. We did not investigate such experimental conditions in the present study, and further investigations are needed to determine under which conditions dual-layer EEG systems may provide an advantage over traditional EEG systems.

Beyond retaining a large number of brain components, pseudo-reference iCanClean (R^2^ = 0.98) was also the fastest of the tested cleaning methods and the least aggressive of the three pseudo-reference iCanClean configurations. Interestingly, the cleaning methods that modified the original EEG signals the most were not those that retained the highest estimated number of brain components. However, we cannot determine whether these greater modifications of the original EEG signals reflect better artifact removal or a loss of physiological information. GEDAI also performed well but required considerably more computation time than the other approaches. This difference should be considered when processing large datasets or when computational resources are limited. A new version of GEDAI (V1.8), is reportedly 30% quicker than version 1.5 used here.

Interestingly, while pseudo-reference iCanClean with R^2^ thresholds of 0.90 and 0.98 retained the highest estimated number of brain components, an R^2^ threshold of 0.60 resulted in lower dipole residual variances and higher ICLabel brain probabilities. This was observed in both datasets and highlights the influence of the correlation threshold on both the number and characteristics of the retained brain components. However, lower residual variances and higher brain probabilities do not necessarily reflect better preservation of physiological information. These results further highlight the importance of evaluating cleaning methods based on multiple criteria.

The Mind in Motion dataset allowed us to highlight a finding that has rarely been reported in the literature: fewer brain components were retained in older adults than in younger adults, with low-functioning older adults being lower than their high-functioning peers. Liu et al. (2023) previously reported a similar tendency (in the same dataset) and suggested several possible explanations, including (1) age-related changes in scalp properties that may affect electrode–skin impedance, (2) age-related brain atrophy, resulting in a greater distance between cortical sources and scalp electrodes, and (3) more widespread and less specialized brain recruitment in older adults, which may make the separation of individual brain sources more challenging [34]. This finding highlights the importance of an appropriate cleaning pipeline, particularly when studying older adults. Many EEG studies involving source localization exclude participants who do not reach a minimum number of brain components [33], [35], [37]. In recent mobile EEG studies, a threshold of five brain components has been used as an inclusion criterion [33], [38], [39]. Using this inclusion criterion in our Mind in Motion dataset would have led to the exclusion of 16.1% of younger adults, 38.5% of high-functioning older adults, and 33.3% of low-functioning older adults without additional cleaning. In comparison, these percentages were reduced to 0%, 7.7%, and 11.9%, respectively, using pseudo-reference iCanClean (R^2^ = 0.90). These results highlight how the choice of cleaning method can influence participant inclusion and potentially introduce a selection bias in mobile EEG studies investigating age-related changes in brain activity.

Pseudo-reference iCanClean performed better than we initially expected. To our knowledge, only one study using a phantom head has previously investigated this approach, and little was known about its performance on mobile EEG recordings [11]. The computational cost of running AMICA for each cleaning configuration limited the number of parameters we could investigate in the present study. Further investigations are needed to identify the optimal parameters for pseudo-reference iCanClean, notably the correlation threshold, the moving window duration, and the frequency range used to generate the pseudo-reference signals. Such optimization could further improve the performance of pseudo-reference iCanClean and make it one of the most attractive options for cleaning mobile EEG data.

Interestingly, we observed very similar results across our two datasets despite the large differences between the motor tasks. While walking is a rhythmic and relatively predictable task, table tennis involves more dynamic and unpredictable whole-body movements. The consistency of our results across these two tasks suggests that our findings may be generalizable to a wide range of mobile EEG experiments. Based on our results, we recommend considering pseudo-reference iCanClean as a first option to clean mobile EEG data. However, the nature and magnitude of artifacts may differ depending on the experimental conditions, the EEG system used, and the population studied. Further investigations across other mobile tasks and recording systems are therefore needed to confirm this recommendation. Future comparisons should also consider emerging EEG cleaning methods, notably those based on deep learning, as these methods become further validated for mobile EEG recordings [16], [40].

This study has several limitations. First, we analyzed two existing datasets, and all recordings were collected with the same custom dual-layer EEG system from a single manufacturer (Brain Products). It remains unclear whether the cleaning methods would perform similarly with systems from other manufacturers or with single-layer recordings. Second, our comparison covered only a subset of available cleaning methods and did not include artifact subspace reconstruction or deep learning approaches. Finally, the computational cost of running AMICA for each configuration limited the number of cleaning parameters we could explore. For pseudo-reference iCanClean, we tested three correlation thresholds but kept the moving window duration and the frequency range used to generate the pseudo-reference signals fixed. Other combinations of these parameters may change how the methods compare.

## Conclusion

The present study showed that additional cleaning of mobile EEG data increased the number of retained brain components in both datasets. Among the methods tested, pseudo-reference iCanClean with R^2^ thresholds of 0.90 and 0.98 showed a good compromise between the number of retained brain components, cleaning aggressiveness, and computation time. These methods also have the advantage of not requiring additional noise electrodes and can therefore be used with traditional EEG systems. Our results also highlighted that the choice of cleaning method can influence the number of participants included in mobile EEG studies, especially when studying older adults. Although the differences in cleaning performance between groups were relatively small or uncertain, some cleaning methods may be more appropriate depending on the population studied. Further investigations are needed to determine the optimal parameters of pseudo-reference iCanClean and to better understand the influence of the different cleaning methods on the preservation of physiological information.

## Acknowledgment

This work was supported by the National Institute on Aging of the National Institutes of Health (U01AG061389, R01AG089050, and T32AG062728), and the National Science Foundation (BCS-1835317). Charlotte R. DeVol was supported by the American Heart Association (26POST1566783). The authors acknowledge the University of Florida Research Computing for providing computational resources and support through the HiPerGator supercomputer. The content is solely the responsibility of the authors and does not necessarily represent the official views of the National Institutes of Health.

## Supplementary MATERIALS

**Supplementary Fig. 1:**
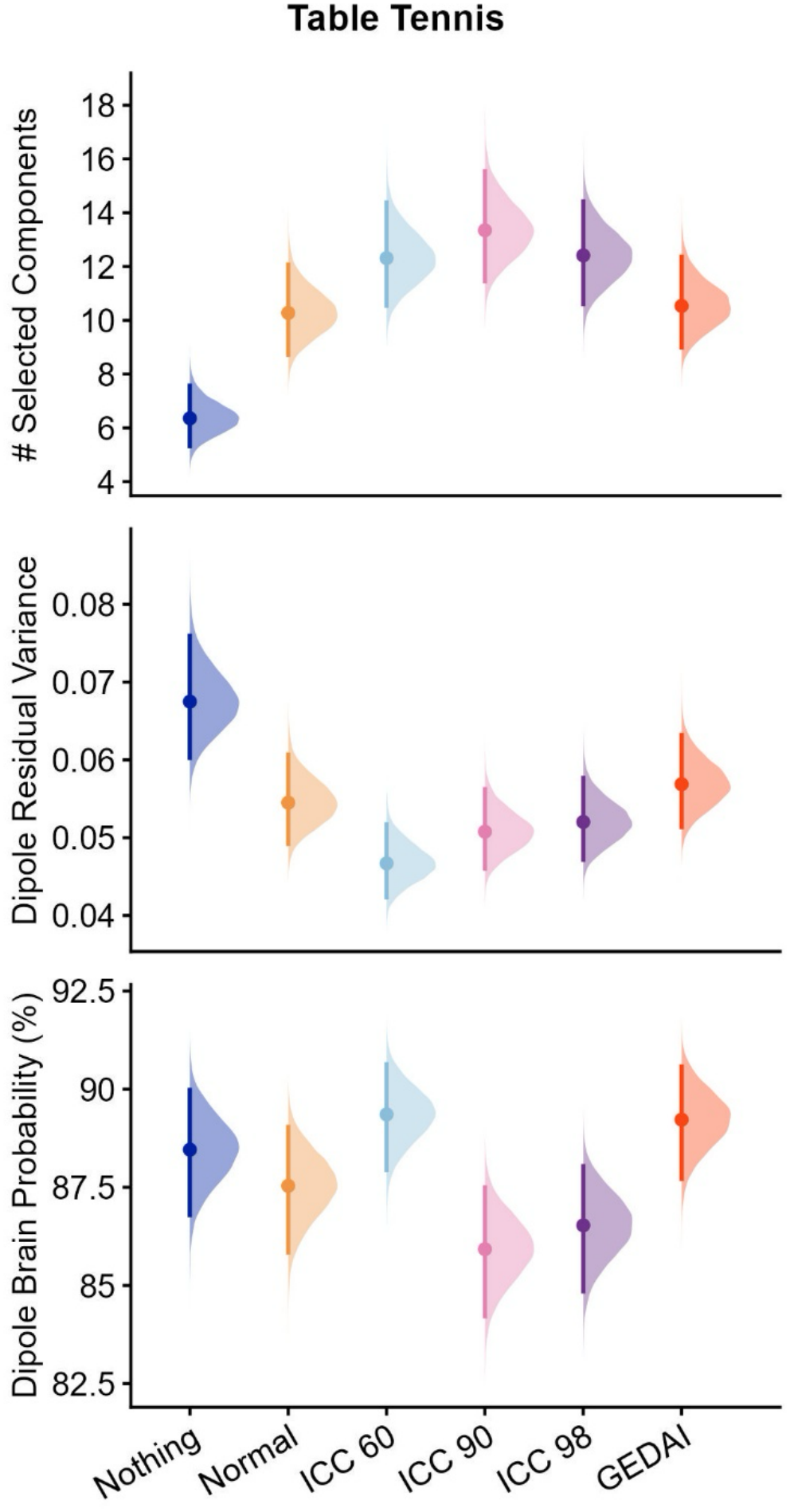
Table tennis data. The half-eye plots show posterior distributions of the model-estimated mean outcome for each cleaning method, colored by method, with posterior medians and 95% credible intervals.

**Supplementary Fig. 2:**
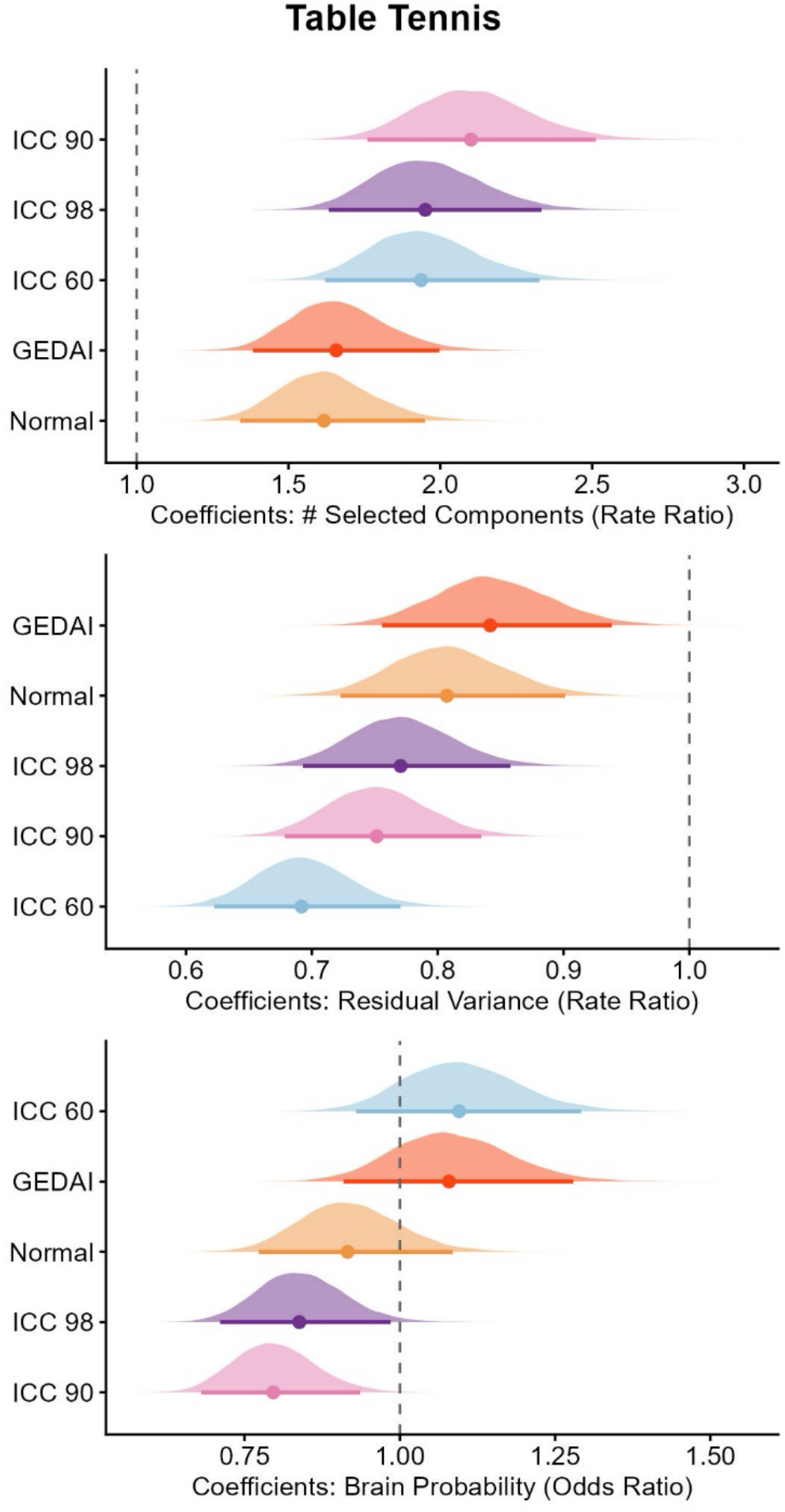
Table tennis data. Coefficient plots show posterior distributions of the method regression coefficients relative to the reference (Nothing). Coefficients for the log-linked outcomes are exponentiated and therefore shown as rate ratios or odds ratios, whereas residual-variance coefficients are shown as differences on the response scale. The density represents the posterior distribution, the point represents the posterior median, and the horizontal interval represents the 95% credible interval. Distributions are colored by cleaning method. Positive rate or odds ratios suggest more brain components, higher residual variance, or higher brain probability compared to the reference.

**Supplementary Fig. 3:**
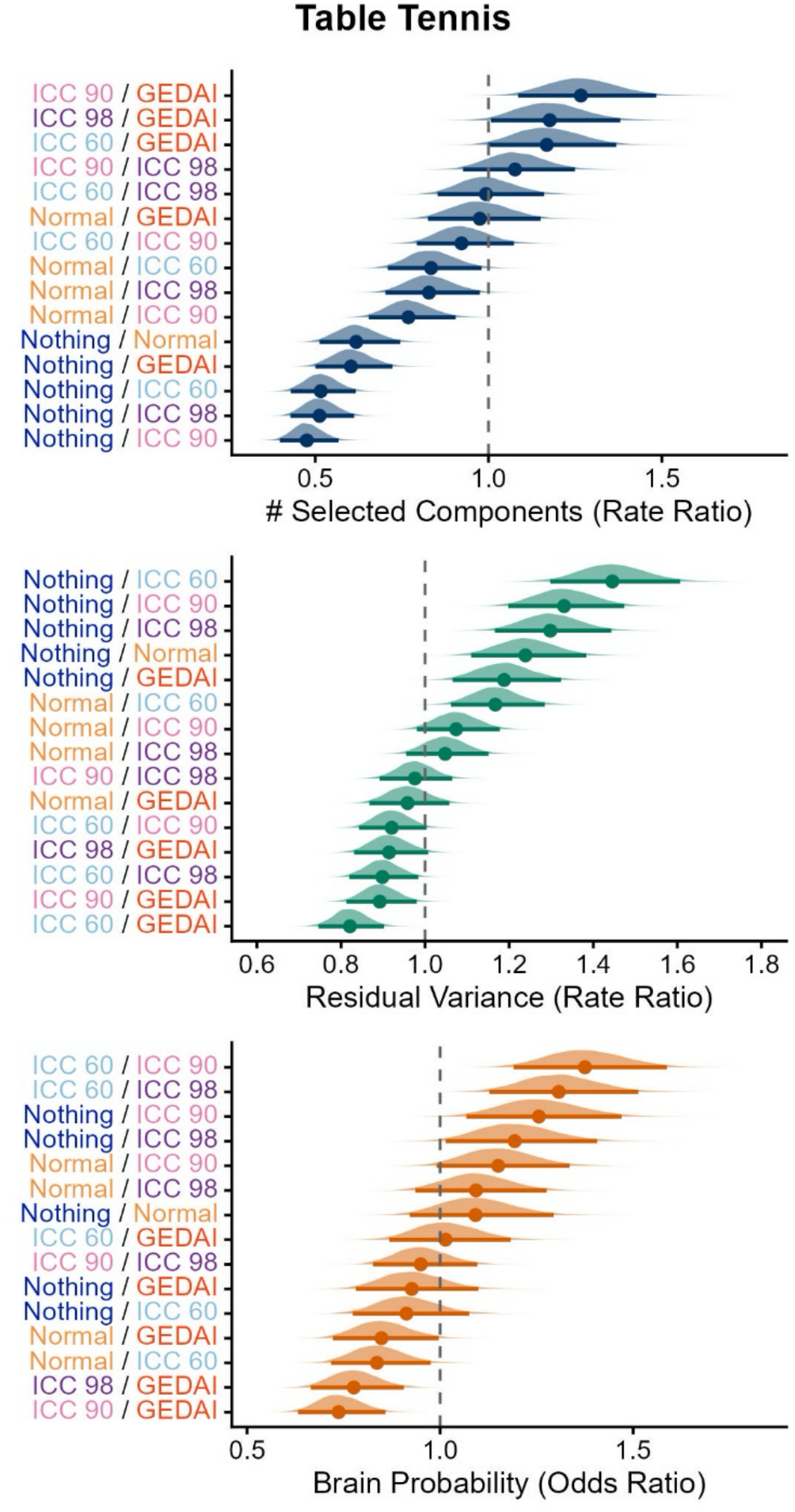
Table tennis data. Contrast plots show posterior distributions for pairwise comparisons between cleaning methods. The density represents the posterior distribution, the point represents the posterior median, and the horizontal interval represents the 95% credible interval. Labels are colored by cleaning method. Positive rate ratios indicate more brain components in the numerator compared to the denominator; such is the case for Normal compared to ICC60. Positive rate or odds ratios indicate more brain components, higher residual variance, or higher brain probability in the numerator compared to the denominator.

**Supplementary Fig. 4:**
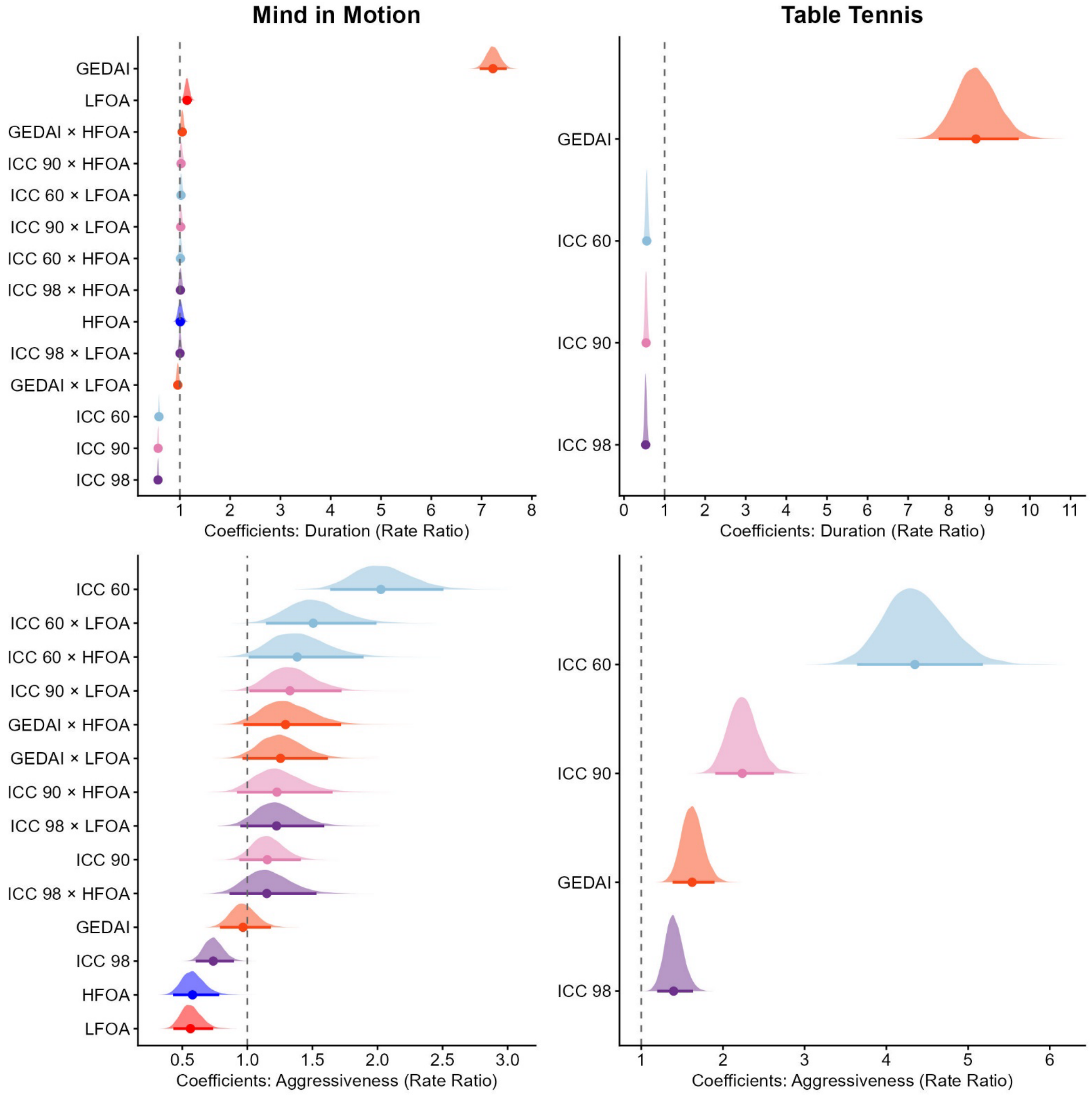
Mind in Motion (Left) and table tennis (Right) data. Coefficient plots show posterior distributions of the regression coefficients relative to the reference (Normal, Young for MiM, Normal for Table Tennis). Coefficients for the log-linked outcomes are exponentiated and therefore shown as odds ratios. The density represents the posterior distribution, the point represents the posterior median, and the horizontal interval represents the 95% credible interval. Distributions are colored by cleaning method. High and low functioning older adults are abbreviated to HFOA and LFOA, respectively. X denotes interacting terms. Positive rate or odds ratios suggest longer durations and higher aggressiveness compared to the reference.

**Supplementary Fig. 5:**
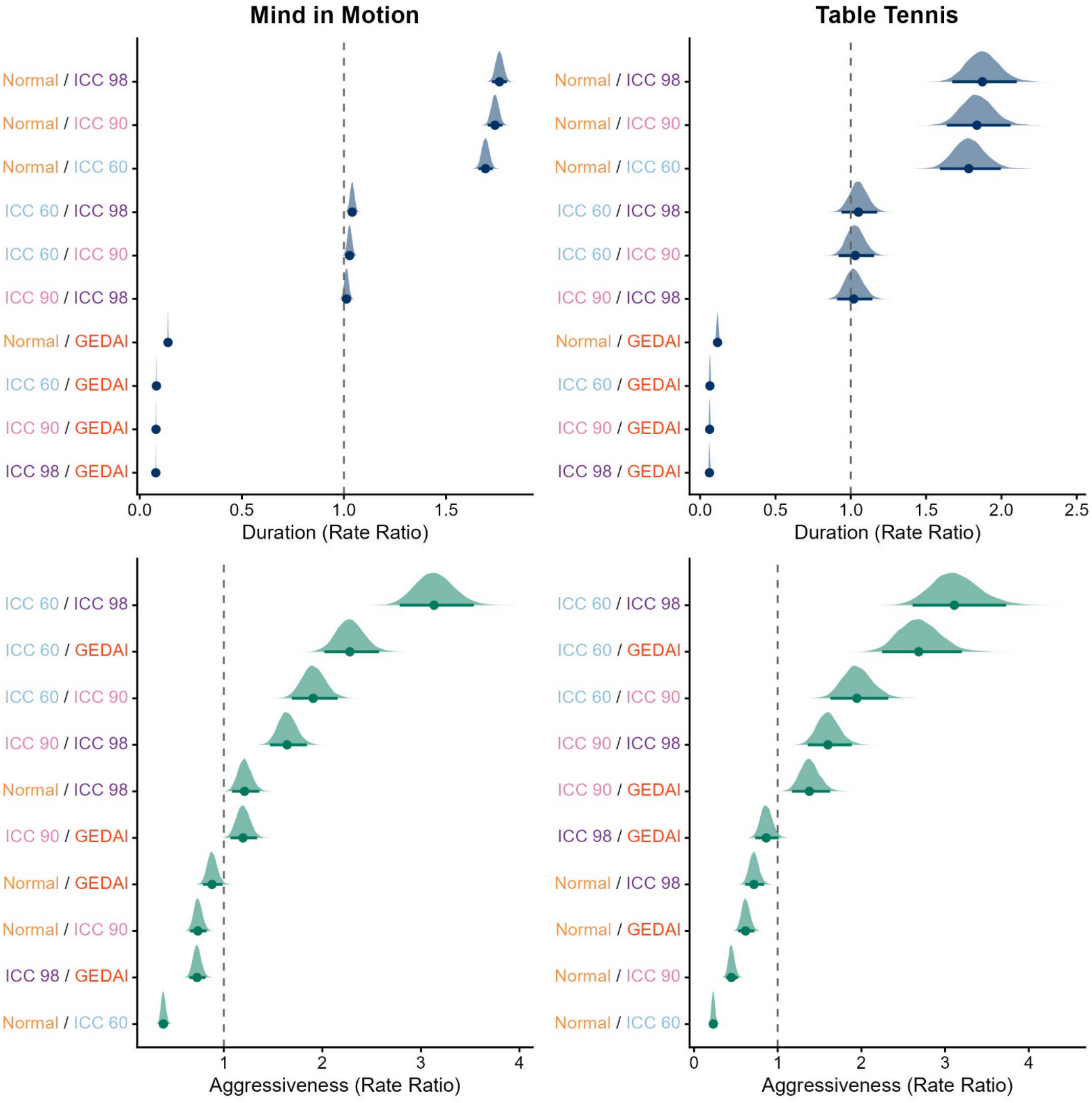
Mind in Motion (Left) and table tennis (Right) data. Contrast plots show posterior distributions for pairwise comparisons between cleaning methods. The density represents the posterior distribution, the point represents the posterior median, and the horizontal interval represents the 95% credible interval. Labels are colored by cleaning method. Positive rate ratios indicate longer durations or higher aggressiveness in the numerator compared to the denominator.

**Supplementary Table 1.** Number and percentage of participants in the Mind in Motion dataset who would have been excluded using a minimum of five retained brain components as an inclusion criterion, for each cleaning method and group. HFOA and LFOA refer to high- and low-functioning older adults, respectively. Bold values highlight the cleaning method resulting in the lowest total number of excluded participants.

| **Methods** | Young (n=31) | HFOA (n=26) | LFOA (n=42) | Total (n=99) |
|---|---|---|---|---|
| Nothing | 5 (16.1%) | 10 (38.5%) | 14 (33.3%) | 29 (29.3%) |
| Normal | 1 (3.2%) | 4 (15.4%) | 13 (31.0%) | 18 (18.2%) |
| ICC60 | 2 (6.5%) | 5 (19.2%) | 7 (16.7%) | 14 (14.1%) |
| **ICC90** | **0 (0%)** | **2 (7.7%)** | **5 (11.9%)** | **7 (7.1%)** |
| ICC98 | 0 (0%) | 3 (11.5%) | 7 (16.7%) | 10 (10.1%) |
| GEDAI | 2 (6.5%) | 3 (11.5%) | 6 (14.3%) | 11 (11.1%) |

